# Genetic analysis of partially penetrant mutants reveals roles for the non-receptor tyrosine kinase SID-3 and deubiquitinase USP-4 in oomycete recognition in *C. elegans*

**DOI:** 10.64898/2026.12.18.775367

**Authors:** Domenica Ippolito, Ming Yi, Michalis Barkoulas

## Abstract

The oomycete recognition response in *Caenorhabditis elegans* links pathogen sensing by C-type lectin receptors in neurons and the intestine to immune gene expression in the epidermis, but the signalling machinery connecting these tissues remains incompletely understood. Here, we screened for mutants defective in induction of the epidermal immune marker *chil-27*. Mutants with complete loss of reporter induction carried mutations in already known regulators, whereas partially responsive mutants revealed roles for the conserved non-receptor tyrosine kinase SID-3 and deubiquitinase USP-4 as regulators of the response. Loss of either gene reduced *chil-27* reporter induction by innocuous pathogen extracts from divergent oomycetes. Tissue-specific rescue experiments implicated SID-3 in neuronal signalling, whereas USP-4 contributes to signalling across neurons, intestine, and the epidermis. Two other systemic RNA interference-associated factors, SID-4 and SID-5, promoted reporter induction, whereas the tested canonical RNA interference components were dispensable. Unlike SID-3, USP-4 also contributed to the activation of the reporter following loss of SKN-1A, which is associated with proteasome dysfunction. These findings identify distinct regulators of oomycete-induced immune gene expression, suggesting a connection between endosomal trafficking, deubiquitination and innate immune signalling. They also demonstrate the value of analysing partially responsive mutants in dissecting complex cross-tissue signalling pathways.

## Introduction

Immune responses to pathogenic infections are vital for the survival of all organisms. *Caenorhabditis elegans* in its natural habitat, consisting of soil, compost, rotting fruits, and leaves (Félix and Braendle 2010), is exposed to a variety of microbes and pathogens, driving the evolution of dedicated mechanisms to respond to these interactions(Wong et al. 2007; Schulenburg and Félix 2017; Radeke and Herman 2021). Lacking an adaptive immune system, professional immune cells, a complement system, and antibody-based recognition, *C. elegans* relies entirely on innate mechanisms (Tse-Kang et al. 2025) to detect and respond to microbial threats (Tran and Luallen 2024; Tse-Kang et al. 2025; Irazoqui, Urbach, et al. 2010; Martineau et al. 2021). Despite the anatomical simplicity, it mounts pathogen-tailored transcriptional programmes upon exposure to diverse microbes (Tse-Kang et al. 2025), including natural infections by bacteria (Pradel et al. 2007; Hodgkin et al. 2013; Meisel et al. 2014; Yuen and Ausubel 2018; O’Donnell et al. 2020), nodaviruses (Félix et al. 2011), microsporidia (Hodgkin et al. 2000; Troemel et al. 2008), fungi (van den Boogert et al. 1992) and oomycetes (Osman et al. 2018), as well as lab infections with human opportunistic pathogens such as *Pseudomonas aeruginosa* (Prakash et al. 2021) and *Staphylococcus aureus* (Irazoqui, Troemel, et al. 2010).

We have previously shown that *C. elegans* recognizes two phylogenetically distinct oomycetes, *Myzocytiopsis humicola* (Osman et al. 2018) and *Haptoglossa zoospora* (Grover et al. 2021), and mounts a protective transcriptional program, known as the oomycete recognition response (ORR) (Fasseas et al. 2021). This response is characterised by the induction of *chitinase-like* (*chil*) genes in the epidermis, which protect animals against infection (Osman et al. 2018). It can be triggered by innocuous oomycete extracts and monitored using a *chil-27p::GFP* reporter (Fasseas et al. 2021). Using this reporter, we identified through forward genetic screens pathogen-recognition machinery acting in different tissues, thereby revealing cross-tissue communication in mounting the immune response. First, we recovered the so-called *chili* mutants (*chil* induction lacking infection), representing constitutive, oomycete-independent *chil-27* expression and comprising mostly epidermal suppressors of the immune response such as *pals-22* (Gang et al. 2022) and *skn-1a* (Grover et al. 2024). Second, we found various *no chili* mutants (no *chil* induction), characterized by complete loss of *chil-27* induction. The latter class includes the transmembrane C-type lectin receptor pairs (CLEC-27/CLEC-35 and CLEC-26/CLEC-36), which represent pattern-recognition receptors for *M. humicola* and *H. zoospora*, respectively, acting redundantly in the AWA neurons and the intestine (Liu et al. 2024). The oomycete recognition pathway is not yet complete. For example, CLEC-mediated pathogen recognition is relayed intercellularly to activate *chil-27* transcription in the epidermis, but the exact mechanisms underlying tissue communication remain incompletely understood.

To close this gap, we extended here our screens for mutants defective in extract-induced *chil-27p::GFP* activation. While previous screens had focused specifically on mutants with complete loss of *chil-27* induction, here we included mutants with partial suppression to potentially dissect the known redundancy within the pathogen recognition pathway. All mutants retrieved from the screen showing complete loss of reporter expression harboured mutations in already known key regulators, indicating that the screen has likely reached saturation for complete suppressors. On the contrary, these partially unresponsive mutants led us to two genes not previously implicated in oomycete sensing. First, *sid-3*, which encodes a broadly expressed non-receptor tyrosine kinase of the ACK (activated *Cdc42*-associated kinase) family, best known for its role in the systemic spread of RNA for interference (Jose et al. 2012). Second, *usp-4* encodes a member of the ubiquitin-specific protease (USP) family of cysteine-type deubiquitinating enzymes, which regulate signalling output by removing mono- or poly-ubiquitin chains from specific target proteins (Clague et al. 2019). In this study, we place *sid-3* and *usp-4* within the ORR signalling network and show that they act at genetically distinct nodes: *sid-3* functions within a neuron-restricted branch downstream of both CLEC-pairs, whereas *usp-4* function is distributed across tissues and is also required downstream of *skn-1a-*mediated proteasome dysfunction (Grover et al. 2024). Together, these findings extend the known ORR signalling network and reveal possible roles for endosomal trafficking-associated machinery and deubiquitination in innate immune signalling.

## Materials and methods

### EMS mutagenesis

EMS mutagenesis was performed as previously described (Liu et al. 2024). Briefly, L4 stage animals carrying the *chil-27p::GFP* reporter were mutagenized with 21.5 mM ethyl methanesulfonate (EMS) (Sigma) in 4 mL M9, for 3 h with intermittent mixing by inversion. Mutagenized animals were then washed 10 times with 15 mL M9 to remove EMS from the suspension and plated onto 90 mm NGM plates seeded with *E. coli* OP50. After brief recovery (4-6 h), 10-15 late L4s were randomly picked into 90 mm plates. After 72 h at 20°C, all F1 gravid adults in each plate were individually bleached and the respective pool of F2 embryos was collected onto new plates containing 400 µL of *M. humicola* extract prepared as previously described (Fasseas et al. 2021). F2 progeny were screened for altered *chil-27p::GFP* induction following exposure to *M. humicola* extract. Mutant lines were confirmed at F3 stage and genomic DNA was obtained from mutant populations without crossing to CB4856 for whole genome sequencing (Novogene, UK). Sequencing data were analysed using MiModD (https://mimodd.readthedocs.io/en/latest/) to generate lists of mutations present in all mutant backgrounds.

### Microscopy

For performing induction assays with oomycete extracts, day 1 gravid adults were bleached, and the collected embryos were plated onto standard NGM-OP50 plates at 20°C. Oomycete extracts from *M. humicola* and *H. zoospora* were made as previously described (Fasseas et al. 2021). Extract treatment was performed by adding 150-200 μL of extract on the NGM plate to fully cover the OP50 lawn. For most experiments, embryos were treated with extract for 72 h and animals were imaged at young adult stage. Animals to be imaged were picked into a drop (5 µL) of M9 containing sodium azide (NaN3) (10 mM) on an agarose pad (2%) made on a glass slide. To document *chil-27p::GFP* expression, we used a Zeiss Compound microscope (AxioScope A1) with images taken using OCULAR (QImaging) and a 10X objective. The intensity of fluorescence was measured with ImageJ (Fiji) from images taken with a 20X objective, and for each worm two regions of interest (ROIs) were selected: Anterior body (from mouth to vulva) and background in the same size and shape. The expression value was calculated as (Anterior body ROI – Background ROI).

### Molecular cloning and transgenesis

For the rescue of *sid-3* and *usp-4* mutants obtained from the EMS screen, respectively, fosmid WRM0620cH09 and WRM0613cC02 carrying the *wild-type* copy of the genes were injected at 20 ng/µL. To generate a construct for pan-neuronal expression of *sid-3,* a fragment containing the gene was PCR amplified from the fosmid DNA using primers P1 and P2. To generate a construct for pan-neuronal expression of *usp-4,* a fragment containing the gene was amplified from fosmid DNA using primers P3 and P4, each fragment was then inserted into the vector pGO29 (*rab-3p::unc-54 3’UTR*) by Gibson cloning, obtaining pDI2 (*rab-3p::sid-3::unc-54 3’UTR*) and pDI6 (*rab-3p::usp-4::unc-54 3’UTR*). For epidermal rescue, the *sid-3* gene fragment was PCR amplified from the fosmid using primers P5 and P6; while *usp-4* was PCR amplified from N2 genomic DNA with the primers P7 and P8. Each gene was then inserted into vector pIR6 (*dpy-7p::unc-54 3’UTR*) by Gibson cloning, generating pDI1 (*dpy-7p::sid-3::unc-54 3’UTR*) and pDI3 (*dpy-7p::usp-4::unc-54 3’UTR*). Similarly, for intestinal rescue, *sid-3* was amplified from fosmid with primers P9 and P6, and *usp-4* was amplified from N2 genomic DNA with the primers P10 and P8; then inserted by Gibson cloning into the vector *vha-6p::unc-54 3’UTR*, obtaining pDI4 (*vha-6p::sid-3::unc-54 3’UTR*) and pDI5 (*vha-6p::usp-4::unc-54 3’UTR*).

pDI1, pDI3, pDI4 and pDI5 were injected into the respective mutant animals at 20 ng/µL. For neuronal *sid-3* rescue, pDI2 was injected at 0.5 ng/µL, and for neuronal *usp-4* rescue, pDΙ6 was injected at 50 ng/µL. All microinjections, except pDΙ6 (which was injected with Addgene #8937, *unc-122p::GFP,* at 20 ng/µl), included *myo-2p::DsRed* as the co-injection marker at 5 ng/µL, along with an empty vector as carrier DNA to bring the total DNA concentration of the mix to 110 ng/µL. The list of all the strains, the plasmids and the sequences of all primers used can be found in Table S1.

### CRISPR-mediated genome editing

To generate the deletions in *usp-4(icb158),* two crRNAs (crRNA1 and crRNA2) were used for the deletion, with one binding toward the 5’ end of the gene and the other toward the 3’ end. The sequences of the crRNAs used can be found in Table S1, as well as the sequence/genomic coordinates of the deleted regions. For the injection mix, 1.4 μL of each crRNA (IDT) (from 34 mM stock) was mixed with 5 μL of tracrRNA (IDT) (from 18 mM stock) and 1 μL of Cas9 protein (IDT) (from 2.5 mg/mL stock) by pipetting several times before incubating at 37°C for 15 min. Following this*, myo-2p::DsRed* was added at concentration of 5 ng/µl as co-injection marker and nuclease-free water was added to bring up the total volume to 20 μL. The mix was centrifuged at 13000 g for 5 min, and a volume of 17 μL was transferred to a new tube, which was then used for injecting the strain MBA281 (*C. elegans* carrying *chil-27p::GFP* reporter). Transgenic F1s were individually picked based on the presence of *myo-2p::DsRed* in the pharynx. Genotyping was performed using the following primers: P11, P12 and P13 for *usp-4(icb158).* The sequences of all primers used can be found in Table S1.

### RNA interference (RNAi)

RNAi by feeding was used as previously described (Timmons et al. 2001). The RNAi clone for *skn-1* was obtained from the ORFeome Library. RNAi plates were made by adding 1 mM IPTG (Thermo Scientific) to NGM to induce the expression of dsRNA along with 40 mg/mL ampicillin and 10 mg/mL tetracycline to select for the *E. coli* HT115 strain carrying the RNAi clones. For *skn-1* RNAi, post-embryonic RNAi treatment was performed, where embryos collected by bleaching gravid adults were added onto RNAi plates, and day 1 adults after 72 h of incubation at 20°C were scored for the phenotype. All experiments were performed in biological triplicates, except the RNAi on *usp-4* tissue-specific rescue lines, Figure 5e, which was performed twice with technical duplicates. At least 50 animals were scored for every condition in each repeat.

### Single molecule fluorescence in situ hybridization

smFISH was performed as previously described (Hintze et al. 2020). Briefly, for smFISH, extract treatment was performed for 4 h on L2 animals before fixation 24 h after bleaching. L2 stage N2, *sid-3(ok973)* and *usp-4(icb158)* animals were fixed with 4% formaldehyde (Sigma-Aldrich) in 1X PBS (Ambion) for 45 min and were permeabilized with 70% ethanol for at least 24 h. Hybridization was performed at 30°C for 16 h. Probe sequences can be found in supplementary Table S1. Imaging was performed using the 100X objective in an inverted and fully motorised epifluorescence microscope (Nikon Ti-eclipse) with an iKon M DU-934 CCD camera (Andor) controlled via the NIS-Elements software (Nikon).

### Quantification and statistical analysis

Graphic representations were performed using the GraphPad Prism 8 software. Data shown in bar graphs indicate the mean, and error bars represent the standard error of proportion. Statistical analysis was performed using GraphPad and MATLAB (R2023b) (The MathWorks) software. A chi-squared test and unpaired t-test were used to evaluate significance as indicated in the respective figure legends. Results were considered statistically significant when p<0.05. Asterisks in figures indicate corresponding statistical significance as follows: *p < 0.05; **p < 0.01; ***p < 0.001; ****p < 0.0001.

## Results

### Genetic dissection of the machinery required for the oomycete recognition response

To identify regulators of the ORR, we conducted a forward genetic screen searching for mutants defective in extract-induced activation of the *chil-27p::GFP* reporter (Fasseas et al. 2021). Screening of ∼70,000 independently EMS-mutagenized haploid genomes yielded 20 independent lines with heritable defects in *chil-27p::GFP* induction upon pathogen extract exposure (Fig. S1a). Among the 20 mutants recovered, 13 exhibited a complete loss of *chil-27p::GFP* induction (No chili “Nch” phenotype from no *chil* gene induction), while the remaining 7 displayed a partial reduction in reporter expression (Fig. S1b). Whole-genome sequencing identified putative causative mutations in 16 out of 20 lines. Notably, all 13 mutants displaying Nch phenotype mapped to previously known regulators of the oomycete-induced immune response (Fig. S1b). For example, we recovered three new alleles of *flor-1* and two of *old-1,* both members of the KIN16 family of kinases and known to act in the epidermis to trigger the ORR (Drury et al. 2023). Furthermore, we recovered one allele of *clec-27* and three of *clec-35,* the heterodimeric recognition receptors acting in sensory neurons and the intestine, as well as two alleles of *ceh-37*, which is the homeodomain transcription factor regulating the expression of the *clec* genes in both tissues (Liu et al. 2024). The repeated isolation of alleles in genes already known to be essential for triggering the oomycete-induced immune response indicates that the screen has reached saturation for mutations that completely abolish the *M. humicola*-dependent induction of the *chil-27p::GFP* reporter.

#### *sid-3* and *usp-4* mutants exhibit reduced induction of the *chil-27* reporter

Because of the redundant nature of pathogen sensing (Liu et al. 2024), we hypothesised that additional mutations showing partial loss of *chil-27p::GFP* induction may help us identify components that act redundantly in different tissues or pathways. To this end, putative causative mutations were identified for 3 mutants showing partial reduction in mounting the response and these corresponded to two independent alleles of *sid-3* and one allele of *usp-4* (Fig. S1b).

To validate the requirement for *sid-3* and *usp-4* in the *C. elegans* response to *M. humicola* extract, we analysed induction of the *chil-27p::GFP* reporter using independent mutants for each gene. We compared the *sid-3* allele retrieved in our screen, *icb144,* which harbours a nonsense mutation truncating the protein at residue 293, with a previously described recessive, strong loss-of-function *sid-3* allele, *ok973* (Tanguy et al. 2017) (Figure 1a). Quantification at the young adult stage showed a significant reduction in *chil-27p::GFP* reporter induction in both alleles compared with wild-type animals following extract exposure (Figure 1b, c). Reintroduction of a wild-type *sid-3* transgene into the *icb144* background restored induction to wild-type levels, confirming that the phenotype results from loss of *sid-3* function (Figure 1b, c).

**Figure 1:**
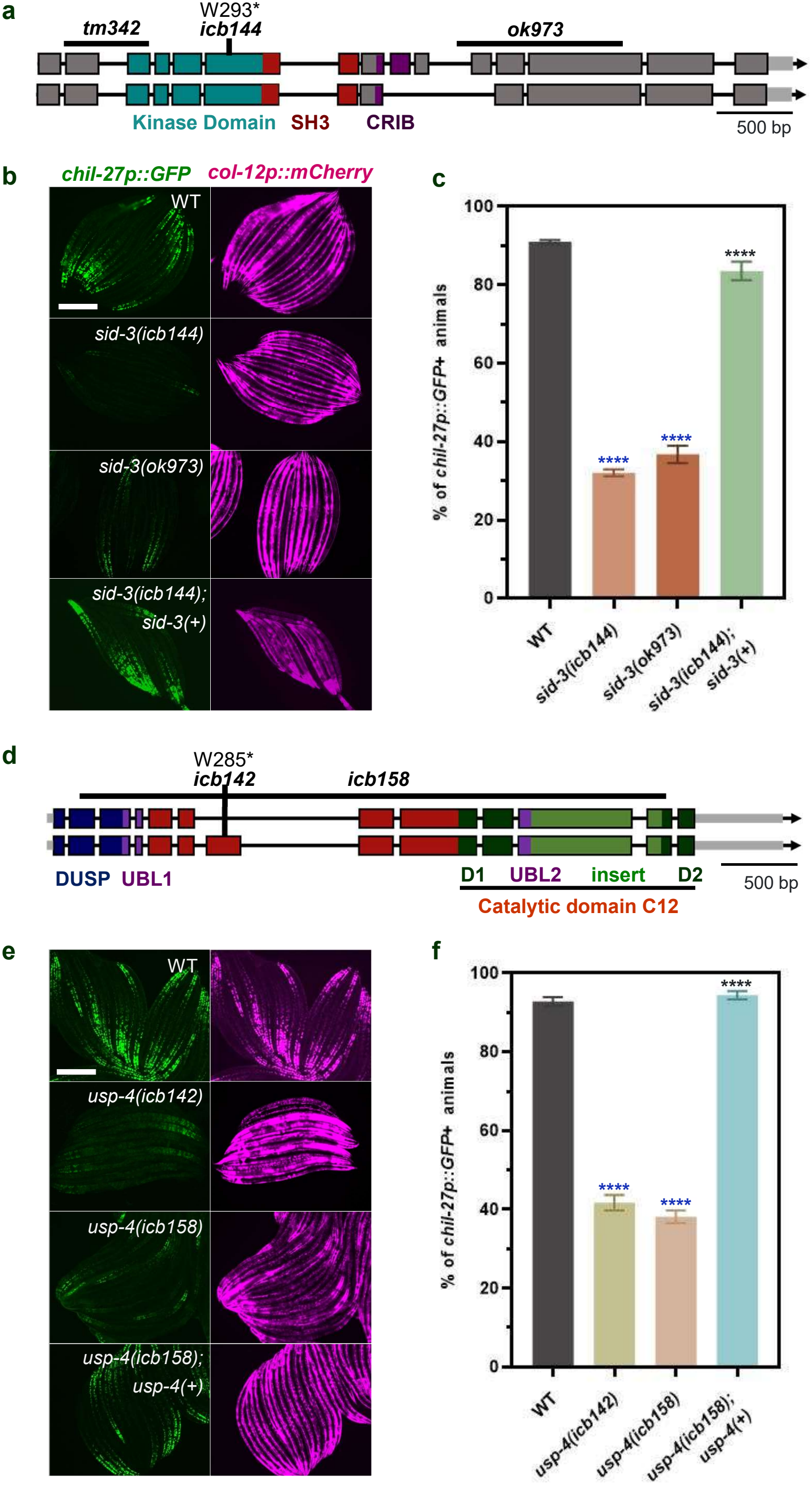
Loss of function of *sid-3* and *usp-4* attenuates the *C. elegans* response to *M. humicola* extract. **(a)** Schematic representation of the *sid-3* gene showing the position of the mutant alleles used in this study. **(b)** Representative images of *sid-3(icb144)* and *sid-3(ok973)* mutant young adults displaying reduced *chil-27p::GFP* induction following exposure to *Myzocytiopsis humicola* extract compared with WT animals and a *sid-3(icb144)* rescue line. Scale bars in (b) and (e) represent 100 μm. **(c)** Quantification of *chil-27p::GFP* induction in the population following exposure to *M. humicola* extract in the two *sid-3* mutant alleles compared with the WT animals and a rescue line carrying a wild-type *sid-3* genomic locus in the *sid-3(icb144)* mutant background. Animals were scored at the young adult stage (*n* ≥ 100 per condition, performed in biological triplicates, \*\*\*\**p <* 0.0001 based on Fisher’s exact test, comparisons to WT shown in blue and to mutant in black). **(d)** Schematic representation of the *usp-4* gene showing the position of the mutant alleles generated in this study. **(e)** Representative images of *usp-4(icb142)* and *usp-4(icb158)* mutant young adults displaying reduced *chil-27p::GFP* induction following exposure to *M. humicola* extract compared with WT animals and the rescue line. **(f)** Quantification of *chil-27p::GFP* induction in the population following exposure to M. *humicola* extract in two *usp-4* mutant alleles compared with WT and a rescue line carrying a *wild-type usp-4* genomic locus in the *usp-4(icb158)* mutant background. Animals were scored at the young adult stage (*n* ≥ 100 per condition, performed in biological triplicates, \*\*\*\**p <* 0.0001 based on Fisher’s exact test, comparison to WT is shown in blue and to mutant in black).

We performed a similar analysis for *usp-4* using two independent alleles: *icb142*, recovered in the screen and carrying a premature stop codon at residue 285, and *icb158*, a deletion allele we generated using CRISPR (Fig. 1d). Both mutants displayed significantly reduced *chil-27p::GFP* induction following extract exposure compared with wild-type animals (Fig. 1e, f). Introducing a wild-type *usp-4* transgene into the *icb158* background restored reporter induction to wild-type levels, demonstrating that the observed phenotype is specifically caused by loss of *usp-4* function (Fig. 1e, f).

Because *chil-27p::GFP* is part of a multi-copy transgene, its reduced induction in *sid-3* and *usp-4* mutants could in principle reflect not a genuine reduction in endogenous *chil-27* transcription, but an indirect effect on the reporter transgene itself. To distinguish between these possibilities, we quantified *chil-27* mRNA levels by single-molecule fluorescence in situ hybridization (smFISH) following exposure to *M. humicola* extract. Consistent with previous results, *wild-type* animals displayed robust induction of *chil-27* transcripts after 4 h of extract exposure, whereas both *sid-3(ok973)* and *usp-4(icb158)* mutants exhibited markedly reduced transcript abundance (Fig. S2a, b), demonstrating that *sid-3* and *usp-4* are required for full activation of endogenous *chil-27* transcription in response to oomycete-derived cues. Together, these results suggest that both *sid-3* and *usp-4* function is required for full induction of *chil-27* expression in response to *M. humicola* extract.

We have previously shown that *C. elegans* can recognise oomycetes that are phylogenetically distinct from *M. humicola*, such as those belonging to the early diverging genus *Haptoglossa* (Grover et al. 2021). We therefore asked whether *sid-3* and *usp-4* are broadly required for responses to divergent oomycete pathogens by examining *chil-27p::GFP* induction following exposure to serial dilutions of *Haptoglossa zoospora* extracts (Fig. S3a). Similar to the response to *M. humicola* extracts, both *sid-3* and *usp-4* loss-of-function mutants showed significant reduction of reporter activation but retained detectable induction.

### *sid-3* and *usp-4* exhibit separate tissue requirements for *chil-27* induction

To study the genetic relationship between the two genes, we constructed a double mutant. Loss of both *sid-3* and *usp-4* did not further reduce the frequency of *chil-27p::GFP*-positive animals compared to *usp-4* mutants (Fig. 2a). Furthermore, reporter fluorescence intensity was similarly reduced in the double mutant and *sid-3* single mutant (Fig. 2b). This result suggested that the two genes do not appear to act redundantly with each other in the oomycete recognition pathway.

**Figure 2:**
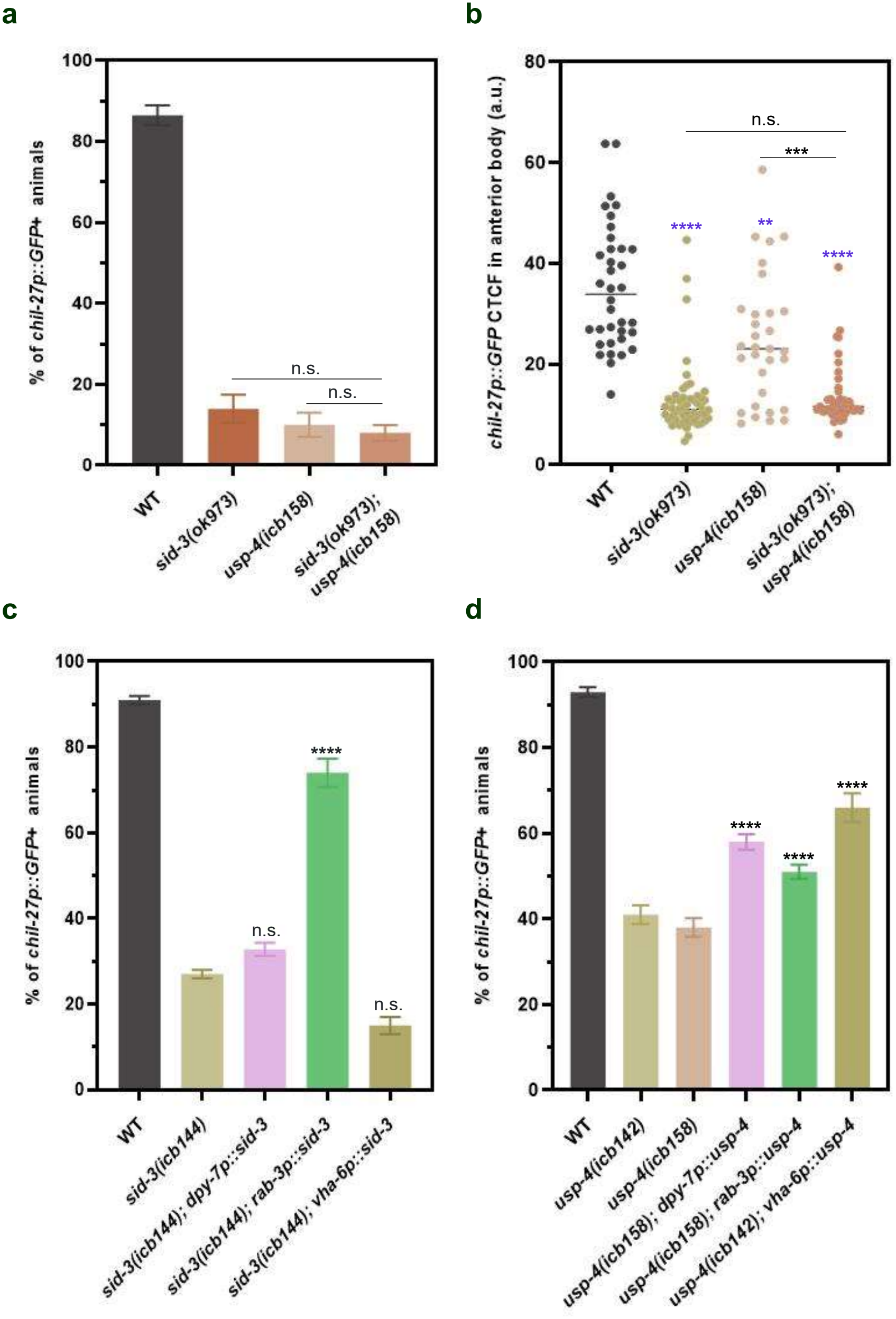
*sid-3* and *usp-4* may function in distinct pathways to mediate *chil-27p::GFP* induction. **(a)** Quantification of the frequency of animals showing *chil-27p::GFP* activation upon extract exposure in the *sid-3(ok973); usp-4(icb158)* double mutant revealed a comparable reduction to that observed in the *sid-3(ok973)* and *usp-4(icb158)* single mutants (*n* ≥ 100 per condition, performed in biological duplicates, \*\*\*\**p <* 0.0001 based on Fisher’s exact test with Bonferroni correction. **(b)** Quantification of *chil-27p::GFP* fluorescence intensity in the anterior body region showed a similar reduction of *chil-27p::GFP* expression in the double mutant as seen in the *sid-3(ok973)* single mutant (*n* >30, \*\*\*\**p* < 0.0001, *** *p* < 0.001, \*\**p* < 0.001, based on Welch’s ANOVA, followed by pairwise Welch’s t-tests with Holm–Bonferroni correction for multiple comparisons. **(c-d)** Tissue-specific rescue of *sid-3(icb144)* (c) and *usp-4(icb158)* (d) mutants using epidermal *(dpy-7),* pan-neuronal *(rab-3),* and intestinal *(vha-6)* promoters driving expression of the *wild-type* locus. Rescue of *sid-3* was achieved only with the neuronally-expressed transgene (c), whereas partial rescue of *usp-4* mutants could be achieved by all three tissues examined (d) (*n* ≥ 175, \*\*\*\**p <* 0.0001 based on Fisher’s exact, comparisons to WT shown in blue and to mutant in black).

To test in which tissues the newly identified genes are likely to act, we performed tissue-specific rescue experiments. Neuronal expression of *sid-3* (*rab-3p::sid-3*) restored *chil-27p::GFP* induction in *sid-3* mutants, whereas epidermal (*dpy-7p::sid-3*) and intestinal (*vha-6p::sid-3*) expression did not (Fig. 2c). By contrast, expression of *usp-4* in neurons, the epidermis, or the intestine each partially rescued *chil-27p::GFP* induction in *usp-4* mutants (Fig. 2d).

To consolidate this result, we asked where the two genes function in relation to the CLEC-35/CLEC-27 pair, the molecular pattern recognition receptors for *M. humicola* (Liu et al. 2024). We have previously shown that loss of either *clec* gene is sufficient to completely abolish *chil-27p::GFP* induction, and that restoring *clec* expression in either the AWA neurons or the intestine is sufficient to restore full reporter induction (Liu et al. 2024). We therefore tested how tissue-specific *clec-35* rescue was affected by the presence of *sid-3* or *usp-4* mutations. In a *clec-35* loss-of-function background (*icb105*), loss of *sid-3* abolished rescue by neuronal *clec-35* expression, but did not affect rescue by intestinal *clec-35* expression (Fig. 3a). Loss of *usp-4,* in contrast, suppressed *chil-27p::GFP* induction following either neuronal or intestinal *clec-35* rescue (Fig. 3b). Together with the tissue-specific rescue experiments above, these results support a neuronal contribution by *sid-3,* whereas *usp-4* likely contributes to signalling in multiple tissues.

**Figure 3:**
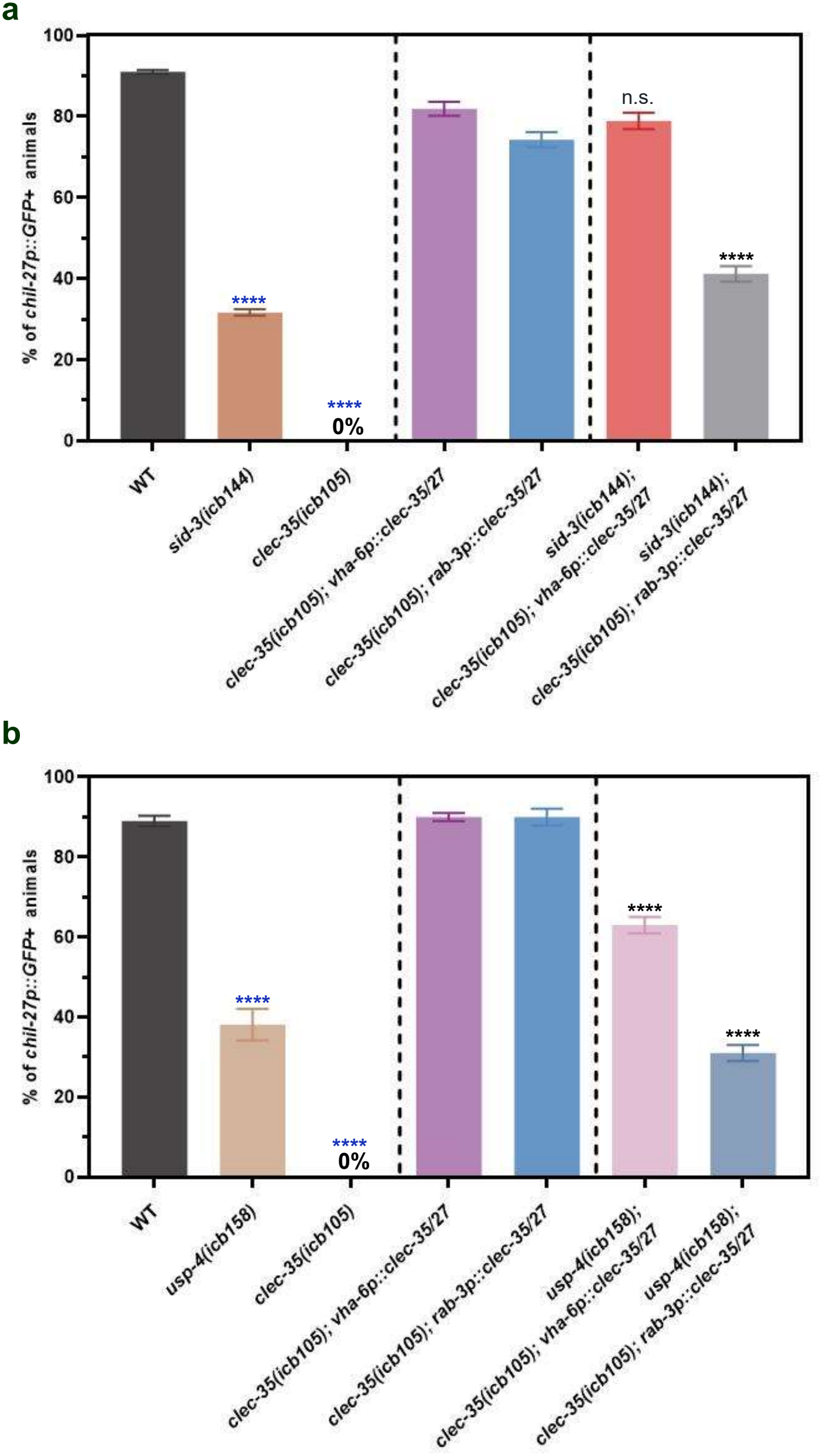
*sid-3* and *usp-4* act downstream of *clec-35/27* in distinct tissues. **(a)** Rescue of *chil-27p::GFP* induction in *clec-35(icb105)* mutant background by a neuronally expressed *clec-35* transgene was impaired in a *sid-3(icb144)* mutant background. The *sid-3(icb144)* mutation had no effect on the intestinal rescue of *clec-35(icb105).* **(b)** The *usp-4(icb158)* mutation suppressed *chil-27* induction in *clec-35* mutant background rescued either in the intestine or neurons (*n* ≥ 300 per condition, acquired in at least three independent experiments, \*\*\*\**p <* 0.0001 based on Fisher’s exact, comparisons to WT shown in blue and to control transgenic line in black).

### Other systemic RNA interference-deficient genes, but not the canonical RNAi machinery, are required for *chil-27* induction

*sid-3* is one of several systemic interference-deficient (*sid*) genes, that act together to mediate the uptake and the cell-to-cell spread of RNAi silencing signals (Jose et al. 2012). To determine whether additional components of the systemic RNAi pathway also contribute to *chil-27* activation, we examined the induction of the *chil-27p::GFP* reporter in mutants lacking three other *sid* genes, *sid-1* (Shih and Hunter 2011), *sid-4/nck-1* (Bhatia and Hunter 2022) and *sid-5* (Hinas et al. 2012). Like *sid-3* mutants, *sid-4* and *sid-5* loss-of-function mutants showed significantly impaired *chil-27p::GFP* induction following *M. humicola* extract exposure. Furthermore, combining *sid-4* mutations with the *sid-3* mutant background did not further reduce reporter activation, with population response remaining at levels comparable to those observed in *sid-3* single mutants (Fig. 4a). While combining *sid-5* with the *sid-3* loss-of-function mutation produced a modest further reduction in this experiment, double mutants still responded and their response (∼22% GFP+ animals) was within the range observed across experiments for the single *sid-3(ok973)* mutants (∼10 -50%). These findings suggest that SID-3, SID-4, and SID-5 may act within the same pathway to promote extract-induced *chil-27* expression, with *sid-3* and *sid-5* possibly contributing in a partially independent manner. This is consistent with their roles in systemic RNAi, where SID-5, an endosome-associated protein, is thought to act at a step distinct from that of other SID proteins in the spread of dsRNA between tissues (Hinas et al. 2012).

**Figure 4:**
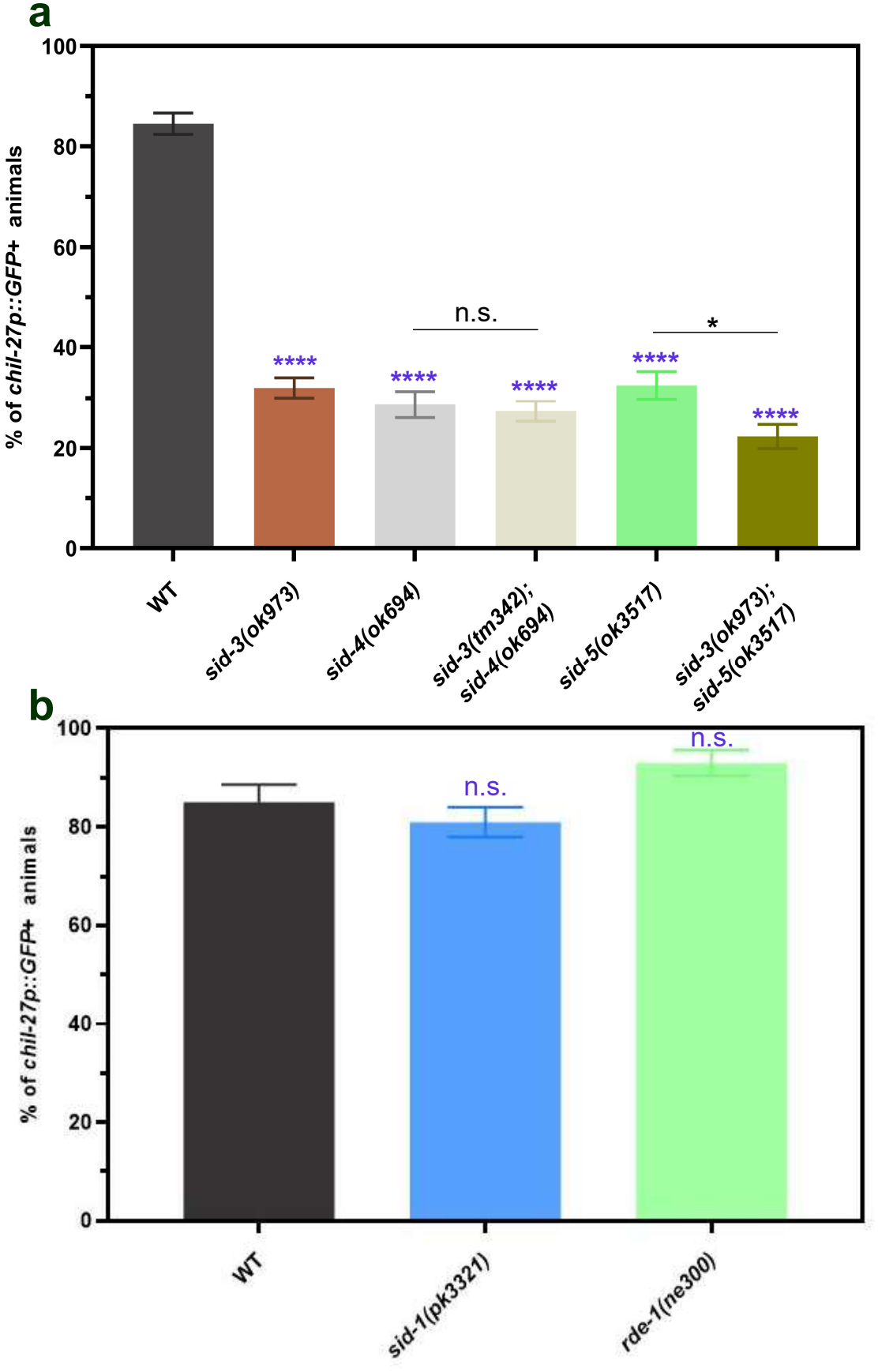
Other systemic interference deficient (*sid*) genes are required for *chil-27p::GFP* induction, whereas the canonical RNA interference machinery is dispensable. **(a)** Loss-of-function mutations in *sid-4 (nck-1)* and *sid-5*, either alone or in a *sid-3* mutant background, significantly reduced *chil-27p::GFP* reporter activation in response to extract exposure. The *sid-3; sid-4* double mutant did not differ from the *sid-3* or *sid-4* single mutants, whereas the *sid-3; sid-5* double mutant showed a further, significant reduction compared with the single mutants (*n* ≥ 100 per condition, n.s. *p >* 0.05; \*\*\*\**p <* 0.0001 based on Fisher’s exact test with Bonferroni correction, comparisons to WT shown in blue and to single mutants in black). **(b)** Disruption of the canonical RNAi pathway did not affect the induction of *chil-27p::GFP* in response to *M. humicola* extract (n = 200 animals per condition, n.s. *p >* 0.05 based on Fisher’s exact test).

To determine whether the canonical RNAi machinery is also required for the ORR induction, we assessed *chil-27p::GFP* induction in mutants defective for core RNAi machinery components, such as *sid-1* and *rde-1* (Tabara et al. 1999; McEwan et al. 2012). Interestingly, disruption of the canonical RNAi pathway did not impair reporter activation following *M. humicola* extract exposure (Fig. 4b). Together, these results indicate that a subset of systemic RNAi-associated factors, but not the tested canonical RNAi machinery, is required for *chil-27* induction in response to oomycete extract.

### USP-4 loss of function suppresses the constitutive *chil-27* expression observed in ***skn-1a* mutants**

We have previously shown that ORR activation can also be triggered independently of oomycete exposure via proteasome dysfunction (Grover et al. 2024) or disruption of the PALS-22/25 module (Reddy et al. 2019; Gang et al. 2022). Having established that SID-3 and USP-4 are required for full *chil-27* expression in response to extract exposure, we decided to investigate whether they modulate *chil-27* induction in response to other triggers. To this end, we examined the effect of *sid-3* and *usp-4* mutations upon loss of *pals-22* and *skn-1a*. Interestingly, loss of SID-3 did not alter the penetrance of reporter induction in the *pals-22(icb89)* mutant background (Fig. 5a). Similarly, constitutive reporter activation in the *skn-1a(mg570)* mutant background was not affected by loss of *sid-3* (Fig. 5b). Loss of *usp-4,* in contrast, produced distinct effects: *chil-27p::GFP* induction was not impaired in *pals-22(icb89); usp-4(icb158)* double mutants compared with *pals-22(icb89)* animals (Fig. 5c). On the contrary, a strong requirement for USP-4 was observed downstream of *skn-1a* pathway: both *skn-1* RNAi*-*induced and constitutive *skn-1a(mg570)-*mediated *chil-27p::GFP* expression were markedly reduced in the *usp-4(icb158)* mutant background (Fig. 5d), supporting a requirement for USP-4 for efficient *chil-27* activation in response to SKN-1A-mediated proteasome impairment.

**Figure 5:**
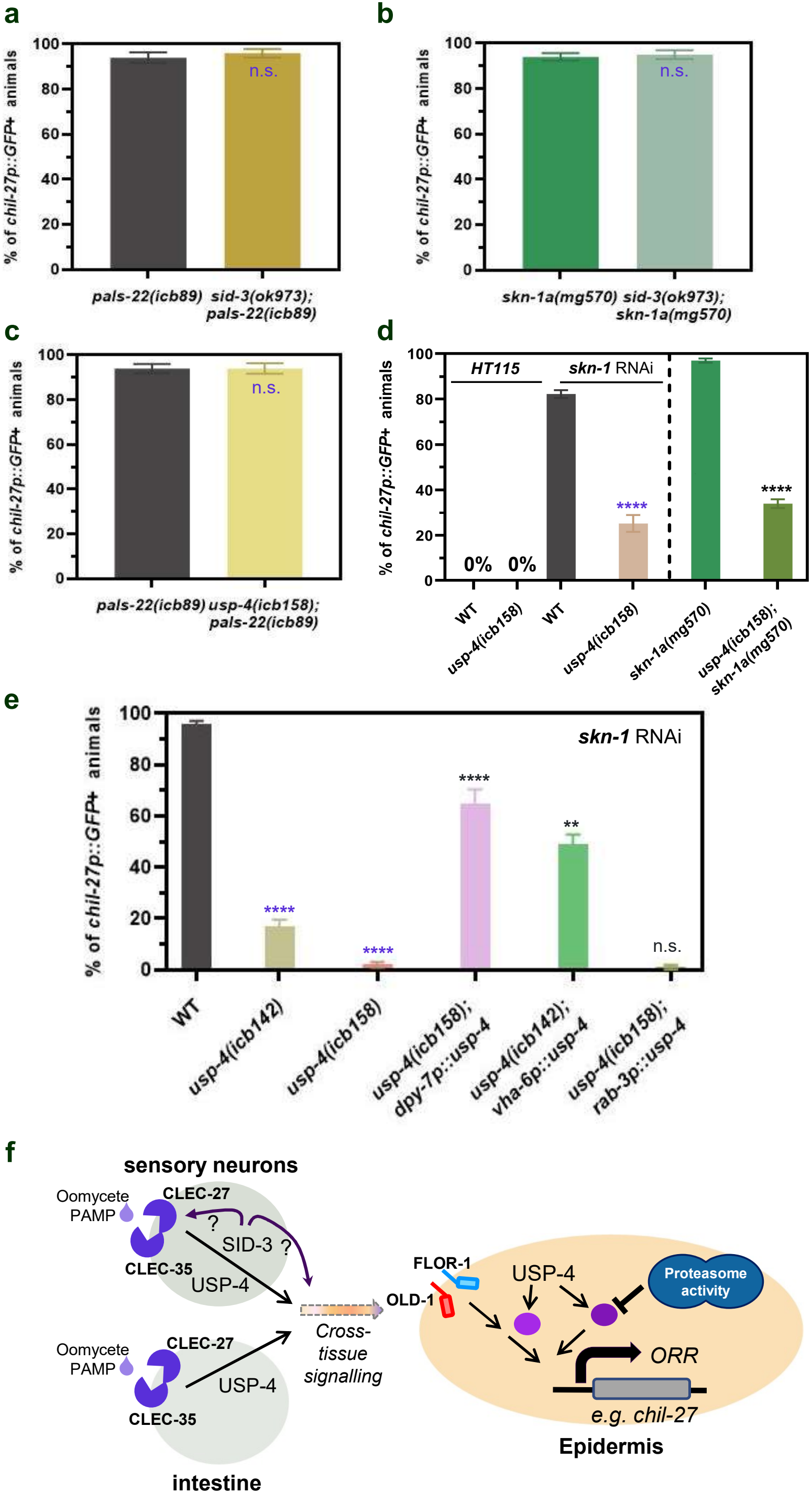
The loss of *sid-3* and *usp-4* affects differently the phenotype of mutants constitutively inducing the expression of *chil-27p::GFP*. **(a)** Constitutive *chil-27p::GFP* reporter induction in the *pals-22(icb89)* mutant background was not affected by the loss of *sid-3(ok973)* (*n* = 100 per condition, n.s. *p >* 0.05 based on Fisher’s exact test). **(b)** Constitutive reporter induction in the *skn-1a(mg570)* mutant background was not reduced by loss of *sid-3* (*n* ≥ 100 per condition, n.s. *p >* 0.05 based on Fisher’s exact test). **(c)** Constitutive reporter induction in the *pals-22(icb89)* mutant background was not reduced by loss of *usp-4* (*n* ≥ 100 per condition, n.s. *p >* 0.05 based on Fisher’s exact test). (**d-e**) Reporter induction mediated by the *skn-1a(mg570)* mutation (d) or by *skn-1* RNAi (e) was strongly reduced in the *usp-4(icb158)* loss-of-function mutant background (*n* ≥ 140 per condition, acquired in at least two independent biological replicates, \*\*\*\**p <* 0.0001 based on Fisher’s exact test). **(e)** Tissue-specific rescue of *usp-4* function in the intestine and epidermis is required for *skn-1* RNAi-mediated *chil-27p::GFP* induction (*n* ≥ 77 per condition, performed in biological duplicates, \*\*\*\**p <* 0.0001 based on Fisher’s exact test). (**f**) Model of the cross-tissue communication underlying oomycete recognition and how SID-3 and USP-4 fit in this pathway.

To determine in which tissue(s) USP-4 functions as part of the *skn-1a*-dependent signalling pathway, we performed tissue-specific rescue experiments. Expression of *usp-4* in the intestine or epidermis restored *skn-1 RNAi*-mediated *chil-27p::GFP* induction (Fig. 5e), indicating that expression in either tissue can support activation of the epidermal immune reporter in response to proteasome dysfunction. Together, these data reveal distinct roles for SID-3 and USP-4 in regulating *chil-27* expression. Whereas SID-3 is specifically required for extract-dependent activation, USP-4 is more broadly required for robust *chil-27* induction downstream of both extract response and proteasome dysfunction, with partitioned functions in both the intestine and epidermis (Fig. 5f).

## Discussion

Forward genetic screens are most informative when they reach saturation, and our recovery of multiple independent alleles of all previously known genes to be required for mounting the ORR provides evidence that the oomycete recognition screen has recovered most, if not all, key complete-response regulators (Grover et al. 2026). In this study, we asked whether mutants with partial defects could enrich our understanding of the underlying pathway. Such defects may reflect redundancy among multiple factors, quantitative contributions from several pathways, or variants that retain some function when complete loss of function is deleterious. The identification of *sid-3* and *usp-4* demonstrates that partial penetrant mutants can uncover conserved regulators linking endocytic trafficking and deubiquitination to innate immunity. In both cases, the identification of nonsense mutations indicates that the partial phenotypic penetrance reflects the underlying genetic pathway rather than the recovery of hypomorphic alleles. The tissue-specific rescue results suggest contributions from multiple tissues, while the double mutants assays did not detect a further reduction in reporter induction compared with single mutants. Notably, both SID-3 and USP-4 are required for responses to *M. humicola* and *H. zoospora* extracts alike, even though these oomycetes are detected through distinct, dedicated receptor pairs (Liu et al. 2024).

SID-3 is a non-receptor tyrosine kinase of the ACK (activated Cdc42-associated kinase) family, while SID-4, corresponding to NCK-1, is a SH2/SH3-domain adaptor (scaffolding) protein and the *C. elegans* ortholog of mammalian NCK1 and 2, a well-established and conserved physical and functional partner of ACK-family kinases (Lettau et al. 2010). SID-5, in turn, is a nematode-specific, endosome-associated protein that partially co-localizes with late-endosomal markers (Hinas et al. 2012). The *sid* genes examined here work at distinct steps of a shared pathway involved in dsRNA uptake, intracellular signalling, and endosomal trafficking (Rocheleau 2012; Lažetić et al. 2018). In *C. elegans*, the SID-3-NCK-1 complex has also been linked to RNAi-independent roles in preventing viral infection (Jiang et al. 2017; Jiang et al. 2019) and in fission of recycling endosomal tubules in concert with DYN-1 (Lažetić et al. 2018). Here we show that, while RNAi itself is dispensable for ORR induction, *sid-3* and two other *sid* genes (*sid-4/nck-1* and *sid-5*) are equally required for *chil-27* induction in response to oomycete extract. Because of the known function of SID-3/SID-4/SID-5 as regulators of endosomal trafficking, we hypothesise that CLEC-27/35-mediated neuronal signalling may depend on receptor internalisation or endosomal sorting as a discrete signalling step. Alternatively, SID-3 may influence the release of the transcellular signal that relays pathogen recognition from sensing tissues to responding tissues (Fig. 5f).

Our results add to a growing body of evidence that the non-receptor tyrosine kinase SID-3 has immune-related functions beyond its known role in systemic RNAi, implicating it more broadly in host-pathogen interactions. Two previous studies placed *sid-3* in the context of viral infection. A forward genetic screen showed that loss of either *sid-3*, the WASP ortholog *viro-2*, or the *sid-4*/*nck-1* ortholog NCK1 blocked an early, pre-replication step of Orsay virus infection (Jiang et al. 2017), whereas another study implicated SID-3 in the transcriptional response to viral infection together with STA-1 (Tanguy et al. 2017). Thus, SID-3 appears to have distinct roles, both as a host factor exploited by the pathogen and as a component of the host response. Because SID-3 regulates endocytic trafficking, it could influence both viral entry and the signalling events that follow, thereby explaining the seemingly contradictory functions in the context of infection. TNK2/ACK1, the human ortholog of SID-3, together with WASL and NCK1, is required for entry of several picornaviruses, including poliovirus, coxsackievirus B3, and enterovirus D68, which are related to the non-enveloped Orsay virus (Jiang et al. 2019). Conversely, TNK2 is dispensable for infection by influenza A virus, an enveloped virus, in human and murine cells (Liu et al. 2025), suggesting that its role is virus- and context-dependent rather than a general requirement for antiviral defence. ACK1 has also been implicated in TLR-driven inflammation and in pathways regulating antitumor immunity (Jing et al. 2022; Sridaran et al. 2022; Wu et al. 2025). Though *C. elegans* lacks the canonical interferon /JAK systems of vertebrates, and its STA-1-dependent antiviral response operates through a distinct STAT pathway (Tanguy et al. 2017), the strongest evolutionary parallel may lie in the conserved use of membrane-trafficking and cytoskeletal machinery at the interface between pathogen entry and host responses. In this context, our study expands the SID-3/ACK-1 function to oomycetes and specifically to pathogen recognition.

Our findings reveal a requirement for USP-4 for mounting the oomycete recognition response both in response to extract treatment and upon impairment of proteasome function. Given that *usp-4* encodes a deubiquitinating enzyme, which typically acts by removing mono- or poly-ubiquitin chains from substrate proteins (Hu et al. 2021), the most plausible model is that USP-4 promotes *chil-27* induction by stabilizing a positive regulator that operates at the convergence point of these pathways. In mammals, USP4 acts on substrates linked to mTORC1 activation in response to EGF and enhances antiviral innate immunity stabilizing RIG-1 and thus boosting type I interferon production (Lijuan et al. 2013; Deng et al. 2019; Hu et al. 2021). In *C. elegans,* USP-4 has only been linked to aging-related protein aggregation (Koyuncu et al. 2025), while other deubiquitinases (DUBs) have been previously linked to immunity. For example, MATH-33, the *C. elegans* ortholog of mammalian USP7, promotes DAF-16/FOXO-dependent host defence by stabilizing DAF-16 (Heimbucher et al. 2015). A genome-wide RNAi screen for antifungal immunity identified *usp-39* as a regulator of the epidermal response to *Drechmeria coniospora* (Zugasti et al. 2016), while *usp-24* was implicated in the AKIR-1-dependent transcriptional response regulating defensive response to fungal infection (Garcia-Sanchez et al. 2021). More recently, USP-14 was shown to activate intestinal immunity through Wnt/β-catenin signalling and to promote resistance to *Pseudomonas aeruginosa* and *Staphylococcus aureus* (Ghosh and Singh 2026). Furthermore, USP-33 was identified as a regulator of resistance to bacterial infection through a CEP-1–CED-3–USP-33 pathway controlling the nucleolar protein FIB-1. This axis provides an example of functional conservation between nematodes and mammals (Chen et al. 2020). USPs have also been described to play negative roles in host immunity. For instance, in zebrafish USP14 removes K63-linked chains from RIG-I and dampens interferon production, favouring viral replication (Zhang et al. 2026), and a CRISPR screen of the mammalian DUB family identified USP14 among the enzymes that inhibit antiviral immunity (Liu et al. 2018). However, in *Drosophila*, Usp14 stabilizes the antiviral factor Cactin and restricts Drosophila C virus infection (Rong et al. 2024). One conserved enzyme is therefore an inhibitor of immunity in some lineages and an activator in others. USP4 shows the same dual functions within a single model: indeed, in mammals it dampens TNFα, IL-1 and TLR–NF-κB signaling by deubiquitinating TAK1 and TRAF6 (Fan et al. 2011), and in colorectal tumours suppresses antitumor interferon responses through IRF3 (Zhou et al. 2024) but positively regulates RIG-I-mediated antiviral response through stabilization of RIG-I (Wang et al. 2013) and regulation of TRAF6-dependent NF-κB activation to restrict enterovirus 71 (Xu et al. 2018). Defining the substrates through which USP-4 acts in different tissues and contexts will be important for determining in the future its exact role in oomycete recognition. Given that *C. elegans* lacks canonical vertebrate pathways such as RIG-I–interferon and NF-κB signaling, the evolutionary parallel may lie in the use of reversible ubiquitination to regulate immune signalling and cellular stress responses (Garcia-Sanchez et al. 2021).

## Data availability statement

### Lead contact

Further information and requests for resources and reagents should be directed to and will be fulfilled by the lead contact, Michalis Barkoulas.

### Materials availability

All reagents generated in this study are available from the lead contact without restriction.

### Data availability

The authors affirm that all data necessary for confirming the conclusions of this article are represented fully within the article and its tables and figures.

## Acknowledgements

We thank Manish Grover, Mark Hintze for help with mutagenesis, Lennard Moschner for help with cloning. We also thank Craig Hunter and Dominique A. Glauser for reagents. Some strains were provided by the CGC, which is funded by NIH Office of Research Infrastructure Programs (P40 OD010440).

## Funding

This work was supported by the Wellcome Trust [219448/Z/19/Z]. DI was the recipient of a postdoc mobility fellowship from the Swiss National Science Foundation (P500PB_214381).

## Conflicts of interest

The authors declare no competing interests.

---

**Figure S1:**
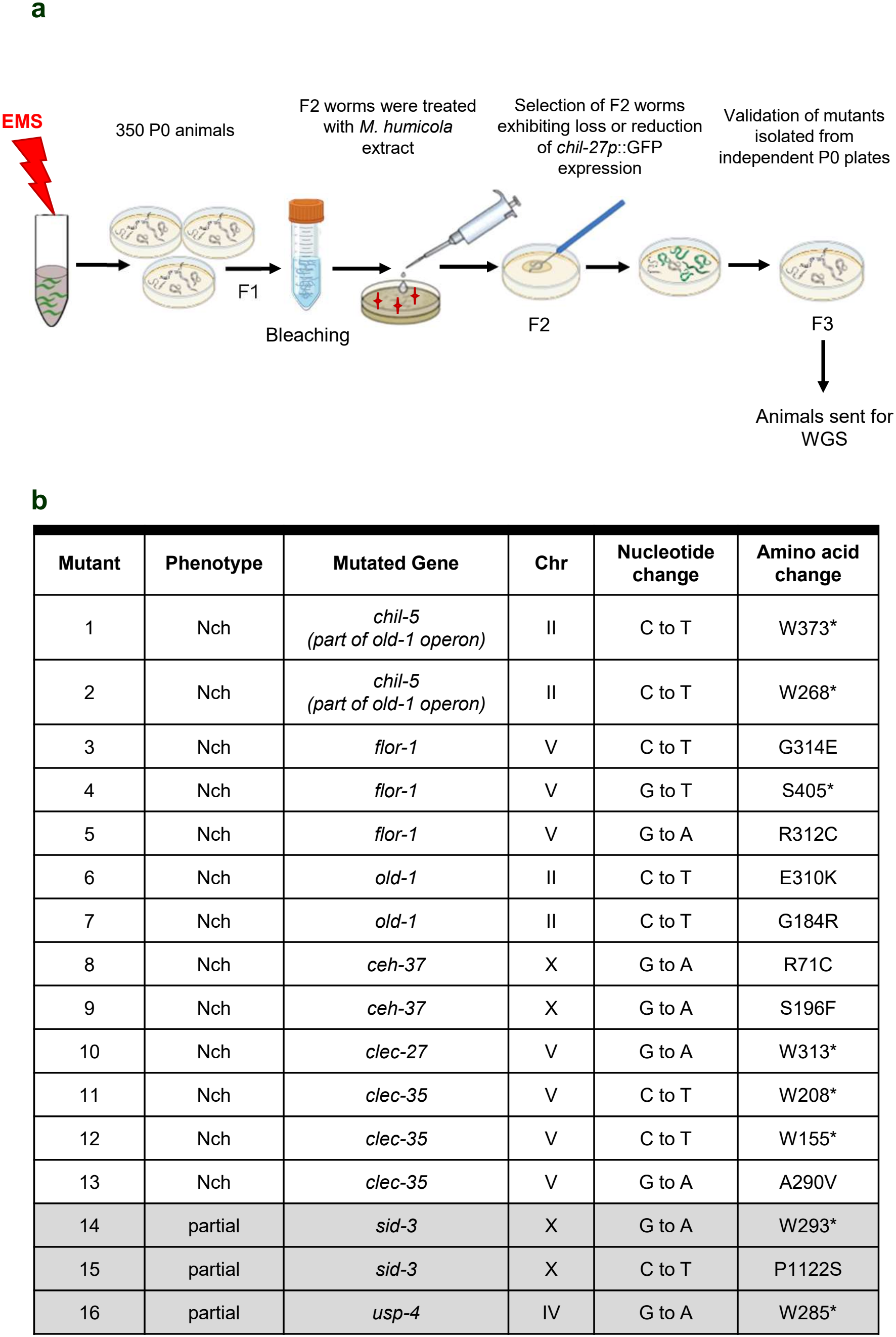
Forward genetic screen for regulators of *M. humicola* extract response is saturated for complete suppressors of the immune response. **(a)** Schematic overview of the forward genetic screen used in this study. **(b)** Summary of screen results and description of 16 out of 20 mutants isolated. All complete suppressors carried mutations in genes previously identified as essential regulators of the oomycete-induced immune response. For the remaining 4 partial mutants there was no causative mutation identified.

**Figure S2:**
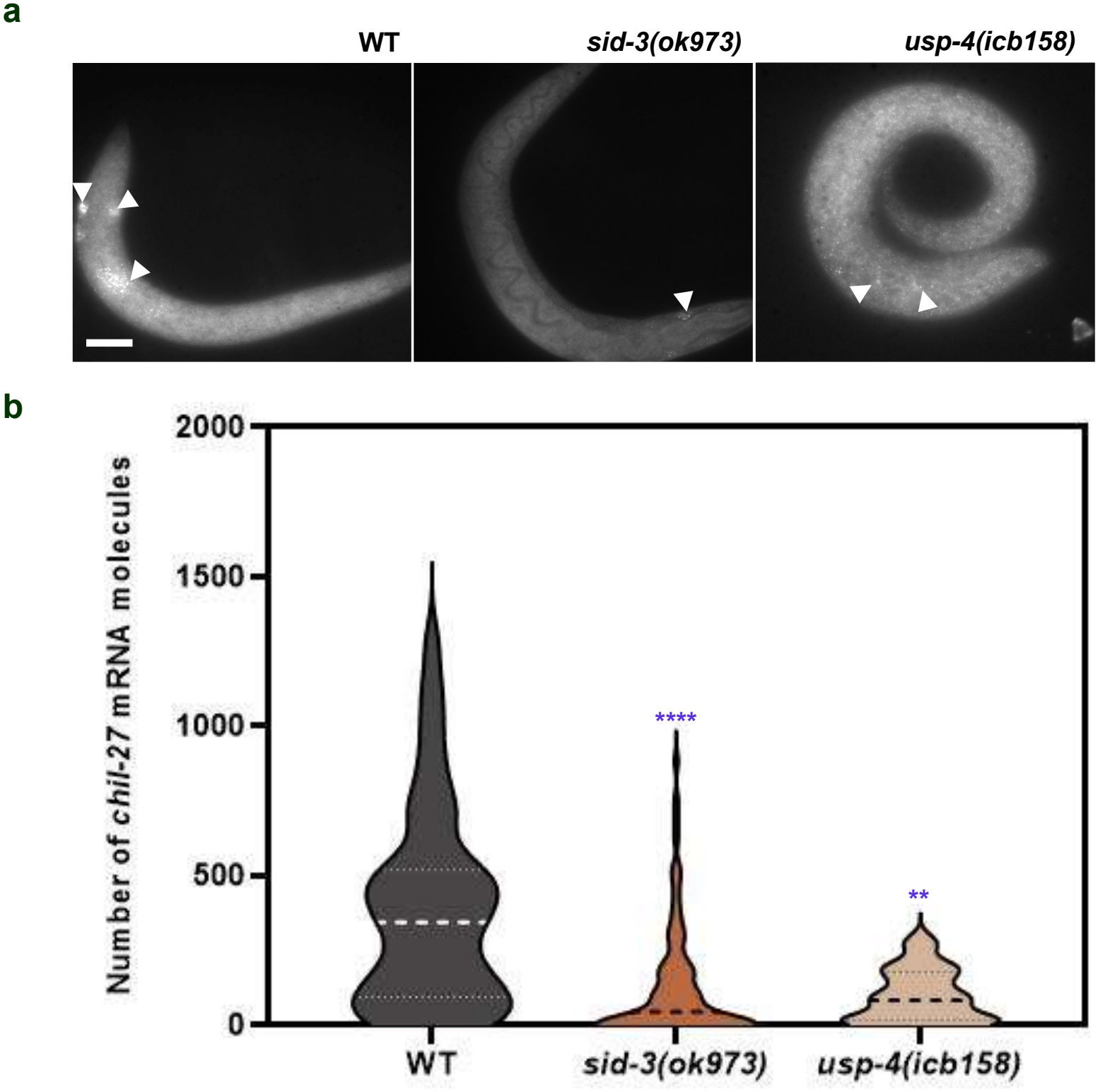
Loss of *sid-3* and *usp-4* reduces *chil-27* expression following *M. humicola* extract exposure. **(a)** Representative smFISH images showing *chil-27* expression in L2 larvae following 4 h exposure to *M. humicola* extract in wild-type, *sid-3(ok973),* and *usp-4(icb158)* mutant animals. Scale bar is 10 µm. **(b)** Quantification of *chil-27* transcript abundance by smFISH in L2 larvae following 4 h exposure to *M. humicola* extract revealed a strong reduction in expression in *sid-3(ok973)* and *usp-4(icb158)* mutants compared with WT animals (*n* ≥ 12 per condition, ^∗∗∗∗^*p <* 0.0001 or ^∗∗^ *p <* 0.01 based on Mann-Whitney test).

**Figure S3:**
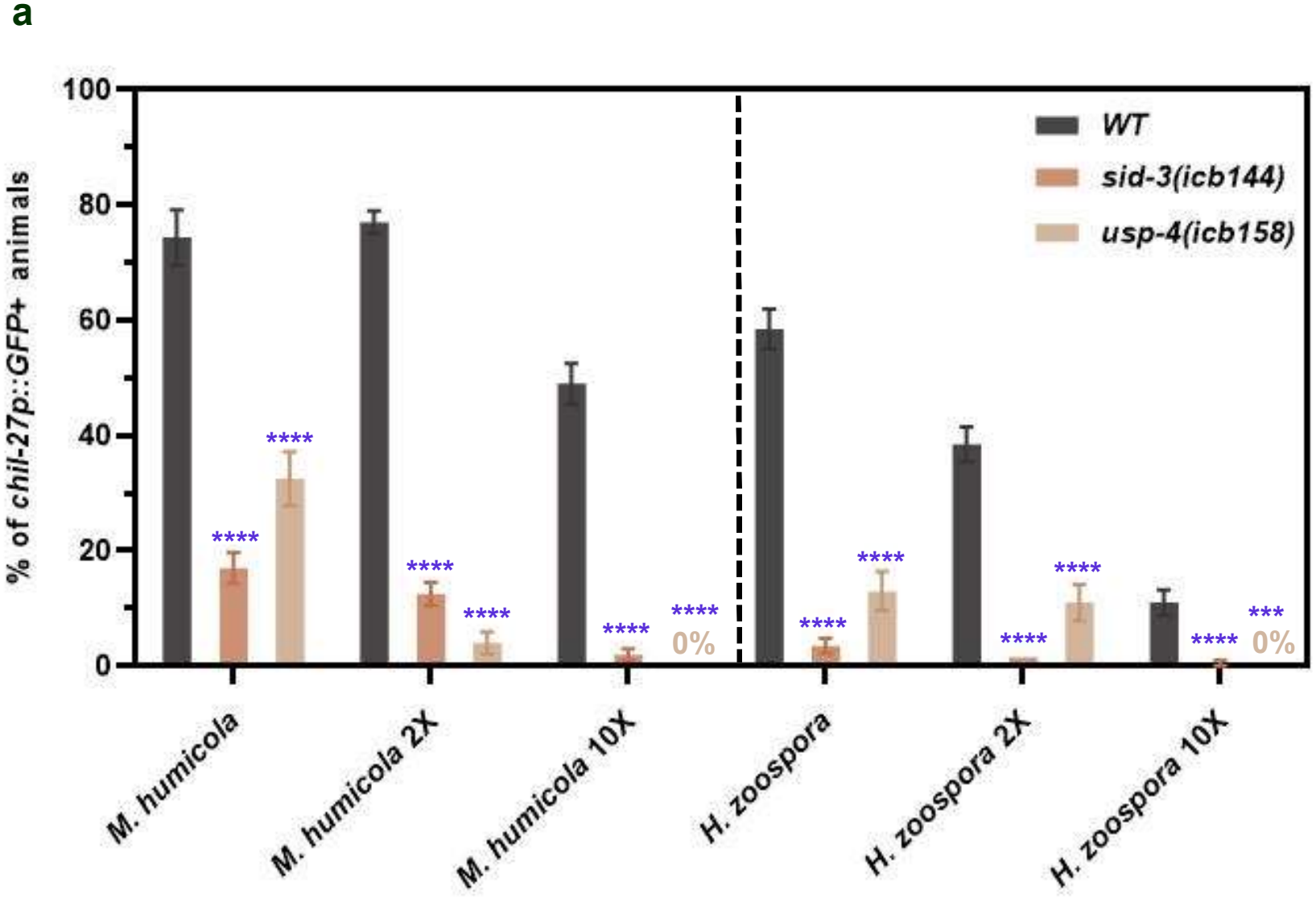
Loss-of-function mutations in *sid-3* and *usp-4* impair *C. elegans* responses to divergent oomycete species. **(a)** Analysis of responses to serial dilutions of oomycete extracts from *H. zoospora* and *M. humicola* (*n* ≥ 100 per condition, performed in biological duplicates, \*\*\*\**p* < 0.0001 based on Fisher’s exact test).

